# Structural basis of R-loop mediated cGAS-STING immune surveillance

**DOI:** 10.64898/2026.12.12.773604

**Authors:** Xia Liu, Joelle-Ann Joseph, Alexandra Furney, Hanh My Hoang, Yi Lasanajak, Siarhei Kharytonchyk, Joshua Pak, Annalise Holland, Taylor S. White, Golden D. Chen, Song Xuezheng, Blaine Roberts, Charles Bou-Nader

## Abstract

The cGAS-STING-dependent immune response is activated by dsDNA or DNA-RNA hybrids, with the latter produced by R-loop dysregulation. To understand how heteroduplexes stimulate cGAS, we determined its structure bound to a DNA-RNA hybrid revealing that four distinct sites on cGAS engage hybrids for activation. Three of these sites overlap with the dsDNA-binding interface but are non-identical, with residues contacting either dsDNA or heteroduplexes or both. The fourth site is uniquely required for DNA-RNA hybrid sensing with tumor-associated mutations reducing cGAS stimulation, thus increased multivalent interactions expands cGAS specificity. cGAS binds the heteroduplex in the A-form geometry with a distinct trajectory relative to B-form dsDNA to avoid steric exclusion. DNA-RNA hybrid recognition induces conformational changes in cGAS enzymatic core distinct from those triggered by dsDNA binding, driving different stimulatory inputs. Structure-guided substitutions selectively abolished cGAS activation by DNA-RNA hybrids in vitro and in cellulo. Such separation between cGAS dual functionality highlights a strategy broadly applicable to promiscuous nucleic acid binders.

## Main

Cyclic GMP-AMP synthase (cGAS) is an essential innate immune sensor that produces cyclic guanosine monophosphate-adenosine monophosphate (cGAMP) as a secondary messenger to activate the interferon response ^1,2^. The newly synthesized cGAMP binds to the stimulator of interferon genes (STING), thereby triggering a cascade of signaling events that leads to the upregulation of interferon stimulated genes to mount an innate immune response ^3–5^. cGAS recognizes exogenous cytosolic double-stranded DNA (dsDNA) as a proxy for viral infection and is a major defense mechanism against DNA viruses and retroviruses that rely on dsDNA intermediates in their life cycles ^4–6^. cGAS is also a sensor of organelle integrity as nuclear or mitochondrial dysfunction can lead to self-dsDNA spillover into the cytosol, thus stimulating cGAS activity and inducing a sterile inflammatory response ^7,8^. Such cGAS activation by self-dsDNA impacts tumor progression or causes chronic inflammation leading to accelerated aging ^9–11^.

Beyond cGAS activation by viral or self-dsDNA, R-loop accumulation within the genome has emerged as a robust trigger of cGAS-STING signaling ^12–17^. R-loops are branched nucleic acid structures formed of a DNA-RNA hybrid and a displaced DNA strand. Defects in R-loop resolvases disrupt global R-loop levels and trigger the accumulation of cytosolic DNA-RNA hybrids sensed by cGAS ^12,13^. Such dsDNA-independent activation of cGAS induces inflammatory responses leading to the over-production of hematopoietic stem and progenitor cells ^13^ or the activation of a sterile immune response and apoptosis in UWB1 ovarian cancer cell lines and in fibroblasts from patients with ataxia oculomotor apraxia type 2 ^12^. Moreover, self-DNA-RNA hybrids accumulate in fibroblasts from Aicardi-Goutières syndrome patients contributing to chronic inflammation ^16^. Exogenous DNA-RNA hybrids also activate a cGAS-dependent interferon response in immune cells ^15^, suggesting that viral DNA-RNA hybrids produced early during retroviral infection may be sensed by cGAS to curb the infection.

While both dsDNA and DNA-RNA hybrids activate cGAS-STING signaling in cells, dsDNA typically elicits a stronger inflammatory response ^15,17^, yet it remains unknown how DNA homo- and hetero-duplexes trigger different amplitudes of cGAS-STING stimulation. From this perspective, dsDNA adopts the B-form helical geometry while DNA-RNA hybrids are closer to the A-form geometry raising the question of how cGAS recognizes both duplexes as immunogenic. dsDNA interacts with cGAS at three sites (termed sites A, B, and C), which are required for cGAS dimerization and essential for cGAMP production and subsequent signal amplification ^18–27^. These multivalent binding events induce conformational switches in the enzymatic core of cGAS required for productive nucleotide binding and catalysis ^25,26^. Whether DNA-RNA hybrids share a similar activation mechanism is unknown.

In this study, we determined the structure of cGAS bound to a DNA-RNA hybrid, revealing a mode of cGAS activation distinct from that induced by dsDNA. While cGAS uses sites A, B and C to engage with both dsDNA and DNA-RNA hybrid, an additional fourth interface is uniquely involved in sensing DNA-RNA hybrids, hereby termed site D. DNA-RNA hybrid or dsDNA recognition by cGAS induces distinct conformational switches in cGAS leading to differences in the efficiency of cGAS stimulation by both duplexes. We further engineered cGAS variants that respond to dsDNA but not to DNA-RNA hybrids in vitro and in cells, thus revealing separation between cGAS functions by single site substitutions. Overall, this work defines the principles of cGAS-driven immunogenicity of DNA-RNA hybrids and provides a protein engineering framework applicable to an emerging class of multifunctional proteins acting on both A- and B-form nucleic acid duplexes.

### cGAS activation by DNA-RNA hybrids is conserved

To assess how different types of double-stranded nucleic acid structures impact cGAS activity, we first quantified the amount of cGAMP produced by recombinant human cGAS (hcGAS) in the presence of a 50-base pair (bp) dsDNA, DNA-RNA hybrids or dsRNA (Fig. 1a, Extended Data Fig. 1a-b, Extended Data Table 1). dsDNA stimulated cGAMP production by cGAS 7-fold more compared to DNA-RNA hybrids (Fig. 1a). In contrast, dsRNA failed to activate hcGAS despite sharing the A-form helical geometry with DNA-RNA hybrid. hcGAS showed the highest affinity towards dsDNA yet binds dsRNA 3-fold better than the heteroduplex, as measured by biolayer interferometry (BLI) (Fig. 2, Extended Data Fig. 1e-j, Extended Data Table 2). Despite the tighter binding of dsRNA to hcGAS compared to DNA-RNA hybrid, the RNA homoduplex does not trigger cGAS enzymatic activity. This suggests that affinity is not strictly correlated to activation of cGAS signaling. dsRNA exhibited both higher association and dissociation rate constants relative to DNA-RNA hybrids while dsDNA showed the slowest dissociation (Extended Data Fig. 1h-i), indicating the dwell time of the association is a better indicator of the propensity to activate cGAS.

**Figure 1.**
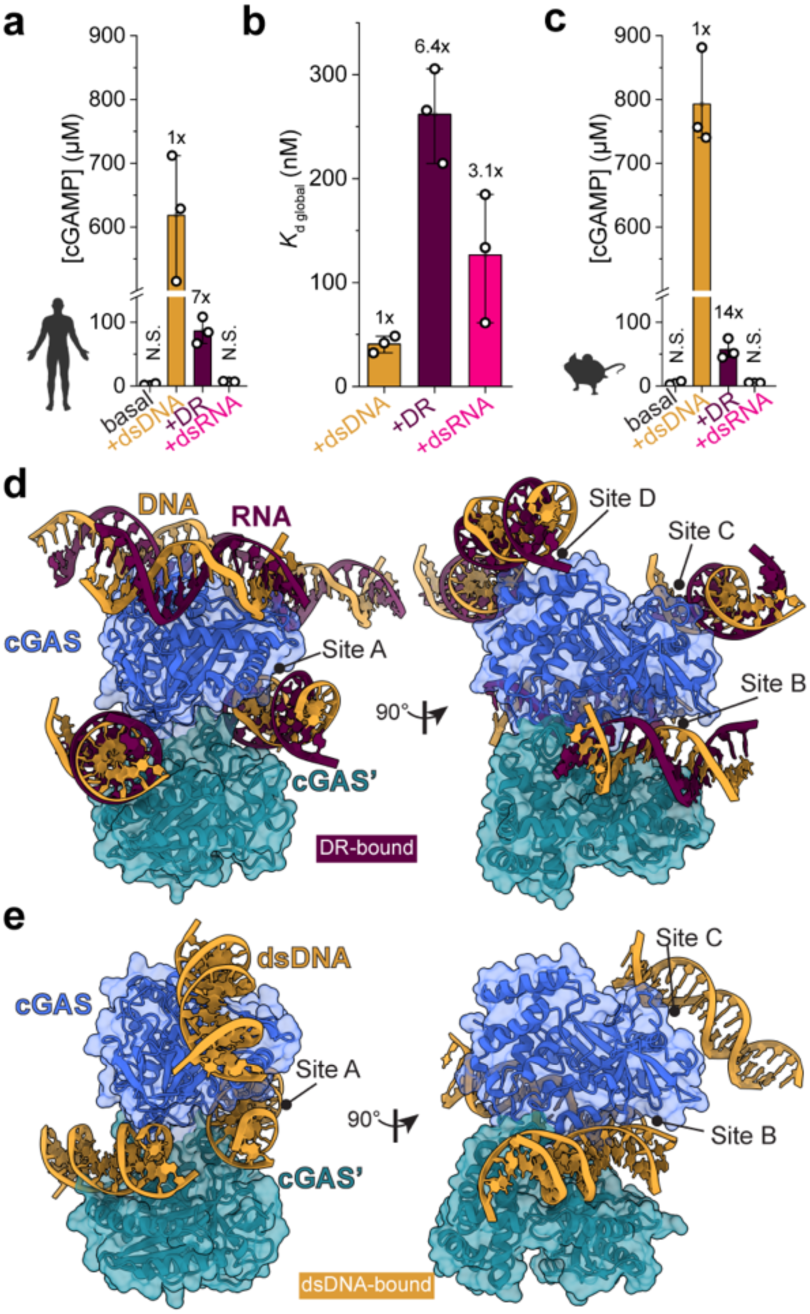
Distinct cGAS biochemical responses and recognition of nucleic acid duplexes. **a** Quantification of cGAMP produced by human cGAS (hcGAS) in vitro in the absence or presence of dsDNA (yellow), DNA-RNA hybrid (purple) and dsRNA (magenta). N.S. indicates no significant cGAMP detected. n =3 biologically independent samples. **b** Measured affinities of hcGAS to dsDNA, DNA-RNA hybrid and dsRNA by BLI. Color scheme same as **a**. n =3 biologically independent samples. **c** Quantification of cGAMP produced by mouse cGAS (mcGAS) in vitro in the absence or presence of dsDNA (yellow), DNA-RNA hybrid (purple) and dsRNA (magenta). n =3 biologically independent samples. **(d-e)** Co-crystal structure of mcGAS bound to DNA-RNA hybrid (this work) or dsDNA (PDB 4K96), respectively. cGAS sites interacting with nucleic acid are labelled, sites A, B, C and D. RNA and DNA strands are in purple and yellow, respectively.

**Figure 2.**
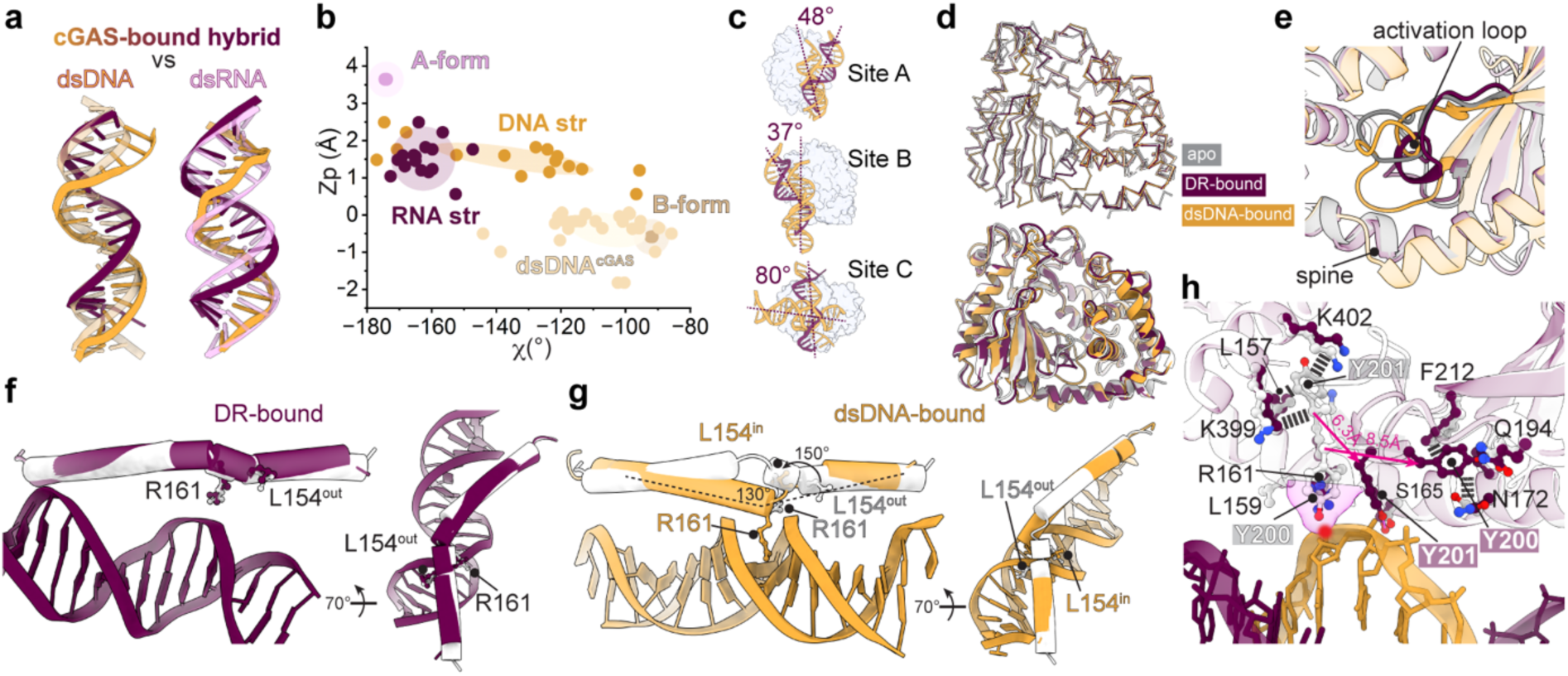
Structural re-organization induced by DNA-RNA hybrid binding to cGAS. **a** Structural superposition of cGAS-bound DNA-RNA hybrid on ideal B-form dsDNA (left, wheat color) or ideal A-form dsRNA (right, pink). **b** Plot of the mean z-coordinate of the backbone phosphorus atoms relative to an individual dinucleotide dimer (Zp) versus the backbone torsion angle between the sugar and the base (χ) for each strand of the cGAS-bound DNA-RNA hybrid or dsDNA. Ideal values for A-form dsRNA and B-form dsDNA are shown in pink and wheat color, respectively. **c** Superposition of DNA-RNA hybrid on cGAS-bound dsDNA at sites A, B and C. Declination angle of the hybrid relative to the bound dsDNA are indicated. **d** Superposition of apo mcGAS (grey, PDB 4K8V), dsDNA-bound cGAS (yellow, PDB 4K96) and DNA-RNA hybrid-bound cGAS (purple, this work) showing Cα traces (top) or cartoon representation (bottom). **e** Zoomed-in view on the activation loop of cGAS from **d**. **(f-g)** Zoomed-in view on the spine from **d** for apo and DNA-RNA hybrid-bound cGAS or apo and dsDNA-bound cGAS, respectively. Color code same as **d**. R161 and L154 are shown in sticks. **h** Structural modeling of apo cGAS bound to DNA-RNA hybrid. Clash with the heteroduplex backbone is shown in red sphere. Magenta arrows indicate distance between Y200 and Y201 between the apo and DNA-RNA hybrid-bound states.

Since the cGAS family is rapidly evolving with species-specific sensitivity to nucleic acids ^19,28,29^ or drug potency ^30^, we tested if the propensity of DNA-RNA hybrids to activate cGAS is unique to hcGAS or more widespread. Recombinant mouse cGAS (mcGAS) was stimulated by DNA-RNA hybrids and dsDNA, with the latter showing 14-fold higher activity (Fig. 1c, Extended Data Fig. 1c-d, Extended Data Table 1). In contrast, dsRNA did not induce any measurable cGAMP production by mcGAS in agreement with in cellulo observations of RNA acting as suppressors of mcGAS activity ^31^. Overall, these functional data highlight that cGAS activation by DNA-RNA hybrids is likely an evolutionarily conserved function.

### Similar cGAS interfaces accommodate both A- and B-form duplexes

To understand how DNA-RNA hybrids bind cGAS yet are less potent at activating cGAMP synthesis relative to dsDNA, we solved the co-crystal structure of mcGAS bound to an 18-bp DNA-RNA hybrid at 2.9 Å resolution (Fig. 1d, Extended Data Fig. 2, Extended Data Table 3). The structure shows that DNA-RNA hybrid promotes cGAS dimerization similarly to dsDNA (Fig.1d-e, Extended Data Fig. 3a-b), yet the heteroduplex-mediated dimer spans a smaller cGAS surface (Extended Data Fig. 3e). The cGAS dimer interface engages the same set of residues when bound to dsDNA or DNA-RNA hybrid with K382 deeply buried in the homodimeric interface (Extended Data Fig. 3a-c). Substitution of the equivalent residue K394E in hcGAS, known to block dimerization ^21^, inhibited cGAMP production in the presence of dsDNA or DNA-RNA hybrids (Extended Data Fig. 3f). This confirms the requirement of cGAS dimerization for activation by both homo- and hetero-duplexes. The structure further reveals that cGAS uses sites A, B and C to form multivalent interactions with both dsDNA and DNA-RNA hybrid (Fig. 1d-e). Nevertheless, DNA-RNA hybrid engages a smaller surface on cGAS and forms fewer hydrogen bonds and stacking interactions with cGAS residues at all three sites compared to dsDNA (Extended Data Fig. 4a-b). The smaller binding interface and reduced number of contacts between cGAS and DNA-RNA hybrid is consistent with the 6.4-fold weaker overall affinity measured for the heteroduplex relative to dsDNA by BLI (Fig. 1b, Extended Data Fig. 1j).

dsDNA and DNA-RNA hybrid share three overlapping binding sites on cGAS, yet their modes of interaction differ at all three sites (Fig. 1d-e). The cGAS-bound DNA-RNA hybrid adopts a helical geometry closest to ideal A-form duplex (Fig. 2a-b, Extended Data Fig. 5a-c). Compared to the B-form geometry of the cGAS-bound dsDNA, the DNA-RNA hybrid has a wider minor groove but narrower major groove (Extended Data Fig. 5b-c). Therefore, the heteroduplex cannot occupy the same position as dsDNA when bound to cGAS due to steric clashes with the enzyme (Extended Data Fig. 5d-f). Instead, the DNA-RNA hybrid binds with a declination angle of 48°, 37° and 80° relative to dsDNA at sites A, B and C, respectively (Fig. 2c). This declination between duplex trajectory explains how cGAS accommodates both A- and B-form helices without requiring major structural rearrangements. Compared to the cGAS-bound dsDNA, the DNA-RNA hybrid orients further away from cGAS to avoid steric hindrance and is less buried between the two cGAS protomers as evidenced by a smaller buried surface area (Fig. 2c, Extended Data Fig. 4c-g).

The change in angular orientation experimentally observed between A- and B-form duplexes bound to cGAS was not predicted by AlphaFold 3 ^32^ (Extended Data Fig. 5g-k). Despite high confidence predictions (0.84 ipTM), AlphaFold 3 positioned the DNA-RNA hybrid identically to dsDNA in a B-form conformation and only recovered sites A and B. This highlights the limits of current machine learning approaches to reliably predict protein-nucleic acid interactions.

Taken together, our structure reveals that cGAS binds DNA-RNA hybrid in the A-form geometry with a distinct trajectory relative to that of B-form dsDNA. This change in binding mode avoids clashes with an A-form helix without the requirement for structural rearrangements but at the cost of fewer overall contacts between cGAS and the heteroduplex relative to a B-form dsDNA.

### DNA-RNA hybrid and dsDNA induce distinct conformational changes to activate cGAS

To understand how DNA-RNA hybrids stimulate cGAS activity without recapitulating the same binding mode as dsDNA to cGAS, we assessed whether both types of duplexes trigger similar conformational changes in the cGAS enzymatic core. Structural superposition of nucleic acid-free (apo), dsDNA- or DNA-RNA hybrid-bound cGAS structures reveals that DNA-RNA hybrids induce a cGAS conformational state intermediate between the inactive and fully activated dsDNA-bound states (RMSD of 0.4 and 0.7 Å for DNA-RNA hybrid-bound structure relative to apo and dsDNA-bound structures, respectively; Fig. 2d, Extended Data Fig. 6a-d).

Upon dsDNA binding, the nucleotidyltransferase (NTase)-core β-sheets containing the catalytic triad, required for coordination of the catalytic Mg^2+^ (E211, D213 and D307), move closer to the center of the active site ^25,26^ (Extended Data Fig. 6e-f). DNA-RNA hybrid binding also induces a repositioning of the catalytic triad in between the apo- and dsDNA-bound states (Extended Data Fig. 2b and 6e-f). Here, the catalytic triad is ∼2 Å away relative to the productive state suggesting nucleotide binding might induce additional changes in the NTase core. Alternatively, this suboptimal re-positioning of the catalytic triad induced by the heteroduplex drives the weaker stimulation of cGAS relative to dsDNA. Facing the NTase-core, the activation loop, important for nucleotide binding, is remodeled and stabilized upon DNA-RNA hybrid binding (Fig. 2e, Extended Data Fig. 2c and 6i-k). Residues 199-203 form a 3_10_ helix that stabilizes the loop (Fig. 2e, Extended Data Fig. 6j). This induced 3_10_ helix in the cGAS activation loop was not seen in previous structures ^18–26^ and opens the active site to receive nucleotides, as evidenced by a larger solvent-accessible surface area of the substrate binding pocket (Extended Data Fig. 6g-h). While the conformation of the activation loop in the apo structure would clash with nucleotides (Extended Data Fig. 6l), the conformation induced by DNA-RNA hybrid is compatible with nucleotide binding (Extended Data Fig. 6m) yet different from the one seen in dsDNA-bound structures (Extended Data Fig. 6n). This suggests that the conformational change in the activation loop induced by the heteroduplex promotes catalysis by facilitating nucleotide binding for cyclization, albeit less efficiently compared to dsDNA.

The difference in conformation of the activation loop upon dsDNA or DNA-RNA hybrid binding is partly attributed to changes in the long helix flanking the activation loop, spanning residues 149 to 184, and termed the ‘spine’ (Fig. 2e-g, Extended Data Fig. 2d). In the DNA-RNA hybrid bound structure, the spine is intact with L154 solvent exposed (L154^out^) and R161 interacting with the backbone of the DNA strand (Fig. 2f). Conversely, dsDNA-binding induces a break in the spine favored by the insertion of R161 in the minor groove (Fig. 2g). This conformational change in the spine flips L154 by 150° towards the active site (L154^in^) where it stabilizes the activation loop. While this dsDNA-specific structural change in the spine remodels the activation loop for catalysis, DNA-RNA hybrid triggers a conformational change in the activation loop by steric exclusion. Indeed, in the inactive state, Y200 in the activation loop forms a cation-π interaction with R161 from the spine (Fig. 2h). Here, Y200 would clash with the incoming heteroduplex and thus Y200 is displaced by 8.5 Å upon DNA-RNA hybrid binding and further stabilized by hydrogen bonding with Q194 and stacking on the spine (Fig. 2h). This rearrangement to avoid steric hindrance between the heteroduplex at site A and Y200 induces a structural switch in the activation loop, prompting the stacking of Y201 on the DNA strand and restoring a cation-π interaction with R161.

Both dsRNA and DNA-RNA hybrid adopt the A-form helix, yet dsRNA exhibits a narrower major groove (Extended Data Fig. 5b-c). Structural modeling of dsRNA onto the DNA-RNA hybrid-bound cGAS structure suggests that dsRNA binding would not clash with Y200 as the strand is shifted away from the aromatic side chain due to the narrower groove (Extended Data Fig. 7a-c). Therefore, the difference in groove widths between dsRNA and DNA-RNA hybrid is likely the reason for the inability of dsRNA to activate cGAS despite sharing a comparable helical geometry and cGAS affinity with DNA-RNA hybrid.

Collectively, these structural insights reveal that dsDNA and DNA-RNA hybrid use distinct mechanisms to activate cGAS. dsDNA induces a break in the spine to stabilize a conformational change in the activation loop, while DNA-RNA hybrid maintains an intact spine but triggers a conformational switch in the activation loop to avoid steric hindrance.

### Redundant but non-identical cGAS interfaces promote homo- and hetero-duplex sensing

Despite diverging functional outcomes of dsDNA and DNA-RNA hybrid binding to cGAS, both duplexes interact with cGAS at sites A, B and C (Fig. 1D-E, 3A-I). These three conserved sites interact with the duplexes mainly by electrostatic interactions (Extended Data Fig. 7d).

Site A covers the largest buried surface for dsDNA and DNA-RNA hybrid (Extended Data Fig. 4a). Here, the duplexes are flanked by the spine and the zinc thumb while also in contact with the activation loop, where Y201 stacks on the DNA backbones (Fig. 3b-c). The minor groove of the DNA-RNA hybrid is tracked by R161 from the spine and S387 from the zinc thumb via hydrogen bonding to the DNA and RNA backbones, respectively (Fig. 3b, Extended Data Fig. 6o). Disruption of Zn^2+^ coordination by C384A-C385A substitution abolishes activation by DNA-RNA hybrid, while S387A reduces it by 10-fold (Fig. 3j). This highlights the zinc thumb is not only structural but engages directly with the heteroduplex. R180 in the spine interacts with the RNA backbone and acts as a ruler of the major groove with R161 (Fig. 3b, Extended Data Fig. 4d and 6o). Contrasting with the DNA-RNA hybrid, R161 interacts with the base of the dsDNA while R180 does not engage with the homoduplex (Fig. 3c). Indeed, R180 substitutions had no impact on cGAS activation by dsDNA yet showed a 2.4-fold reduction in DNA-RNA hybrid-mediated activation (Fig. 3j, Extended Data Table 1). R180 is part of a positive patch at the N-terminus of the spine (K173, R177, R180) which engages the negatively charged RNA backbone. Neutralization of this patch by alanine substitutions blocks cGAS activation by DNA-RNA hybrids without impacting dsDNA sensing (Fig. 3j, K173A-R177A-R180A termed ‘KRR’). R161 acts as a dual marker to match both minor and major grooves of the DNA-RNA hybrid (Fig. 3b, Extended Data Fig. 4d and 6o) with R161A reducing by 93-fold cGAS activity in the presence of hybrids (Fig. 3j). Conversely, R161A had no impact on dsDNA-dependent activity despite contacting the DNA base (Fig. 3c,j). The hybrid-specific functional consequence of R161A is likely because of the larger number of contact points between cGAS and dsDNA at site A which can compensate for the loss of R161. In contrast, the interface with DNA-RNA hybrid at site A is limited and thus each individual contact has a larger overall contribution to recognition.

**Figure 3.**
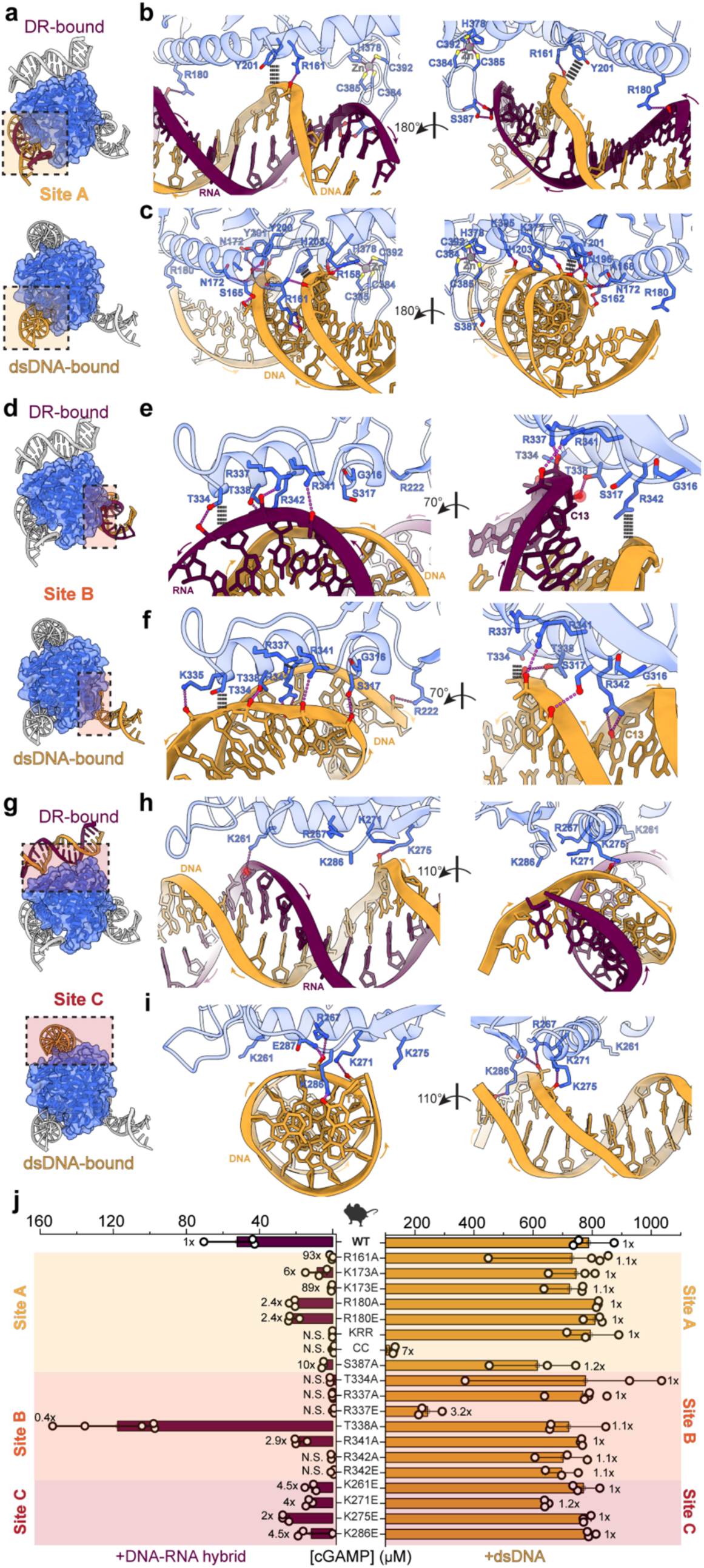
Mechanism of DNA-RNA hybrid binding to cGAS at sites A, B and C. **a** Overall view of cGAS site A bound to DNA-RNA hybrid (DR) or dsDNA. **(b-c)** Zoomed-in view of the binding interface at site A between cGAS and DNA-RNA hybrid or dsDNA, respectively. **d** Overall view of cGAS site B bound to DNA-RNA hybrid (DR) or dsDNA. **(e-f)** Zoomed-in view of the binding interface at site B between cGAS and DNA-RNA hybrid or dsDNA, respectively. **g** Overall view of cGAS site C bound to DNA-RNA hybrid (DR) or dsDNA. **(h-i)** Zoomed-in view of the binding interface at site C between cGAS and DNA-RNA hybrid or dsDNA, respectively. Hydrogen bonds and stacking interactions are shown in magenta dots and black lines, respectively. cGAS residues interacting with either duplex are shown in stick. **j** Quantification of cGAMP produced by mcGAS variants at sites A, B and C stimulated by DNA-RNA hybrid (left, purple) or dsDNA (right, yellow). N.S. indicates no significant cGAMP detected. KRR and CC denote K173A-R177A-R180A and C384A-C385A mcGAS variants, respectively. Fold change in activity relative to wild type is indicated on top of each bar. n =3 biologically independent samples except for R161A, R337A and T338A variants where n =5 biologically independent samples.

Contrasting with site A where both minor and major grooves of the heteroduplex are recognized, site B tracks only the minor groove of both duplexes with some redundancy in the contacting residues (Fig. 3e-f, Extended Data Fig. 4e and 6p). The minor groove of the DNA-RNA hybrid contacts exclusively a small helix of cGAS spanning residues 334-342 (Fig. 3e). The majority of these interactions involve the RNA strand where T334, R337 and R341 recognize three consecutive phosphate backbones. Alanine substitutions of T334 or R337 abolished hybrid-mediated cGAS activation while R341A reduced it by ∼3-fold (Fig. 3j, Extended Data Table 1). None of these three substitutions impacted dsDNA sensing despite T334 and R341 interacting with the backbone of the dsDNA. At the C-terminus of the helix, R342 extends into the minor groove and stacks on the DNA backbone of the heteroduplex while it engages with the C13 base of the dsDNA (Fig. 3e,f). Disrupting this stacking interaction blocks cGAS activation by DNA-RNA hybrid with no functional consequence on dsDNA-mediated activation (R342A, Fig. 3j), reminiscent of the effect seen with R161A in site A. Additionally, T338 is one of only two cGAS residues that interact with the 2ʹ-hydroxyl group uniquely found in the RNA strand, yet T338A increased cGAMP production induced by DNA-RNA hybrids (Fig. 3j), suggesting cGAS evolved sub-optimal signaling efficiency to heteroduplexes.

Site C is the smallest site of the three with a declination angle of 80° between both duplexes (Fig. 2c, Extended Data Fig. 4a). As a result, site C contacts the major groove of the hybrid but the minor groove of the dsDNA (Fig. 3h-i, Extended Data Fig. 4f and 6q). K261 and K275 bridge the major groove of the heteroduplex and recognize the 2ʹ-hydroxyl group of C7 on the RNA and the DNA backbone, respectively (Fig. 3h). These residues do not engage with dsDNA. Instead, R267 and K271 interact with two consecutive DNA backbone while K286 hydrogen bonds to the base of T17 on the opposing strand thus tracking the minor groove of the dsDNA (Fig. 3i). Charge reversal of any of these residues reduced cGAS activation by DNA-RNA hybrids 2- to 4-fold with no impact on dsDNA-based activation (Fig. 3j). Therefore, heteroduplex recognition is sensitive to the overall surface charge of cGAS at site C.

Altogether, cGAS uses overlapping interfaces to recognize dsDNA and DNA-RNA hybrids (Fig. 3). While some cGAS residues interact with both types of duplexes, others are uniquely involved in sensing either homo- or hetero-duplexes. Since DNA-RNA hybrid recognition involves fewer overall contacts compared to dsDNA, the former is more sensitive to disruptive substitutions.

### A fourth cGAS site is uniquely used for DNA-RNA hybrid recognition

In addition to the three cGAS sites shared by homo- and hetero-duplex sensing, DNA-RNA hybrid engages a fourth site not seen in previous dsDNA-bound structures, which we term site D (Fig. 4a-b, Extended Data Fig. 7d-e). The presence of this additional binding interface stems from the 80° declination observed between the homo- and hetero-duplex at site C. Indeed, dsDNA bound at site C would clash with a duplex engaged at site D, whereas a DNA-RNA hybrid occupying site C is compatible with concerted binding to site D (Fig. 4d).

**Figure 4.**
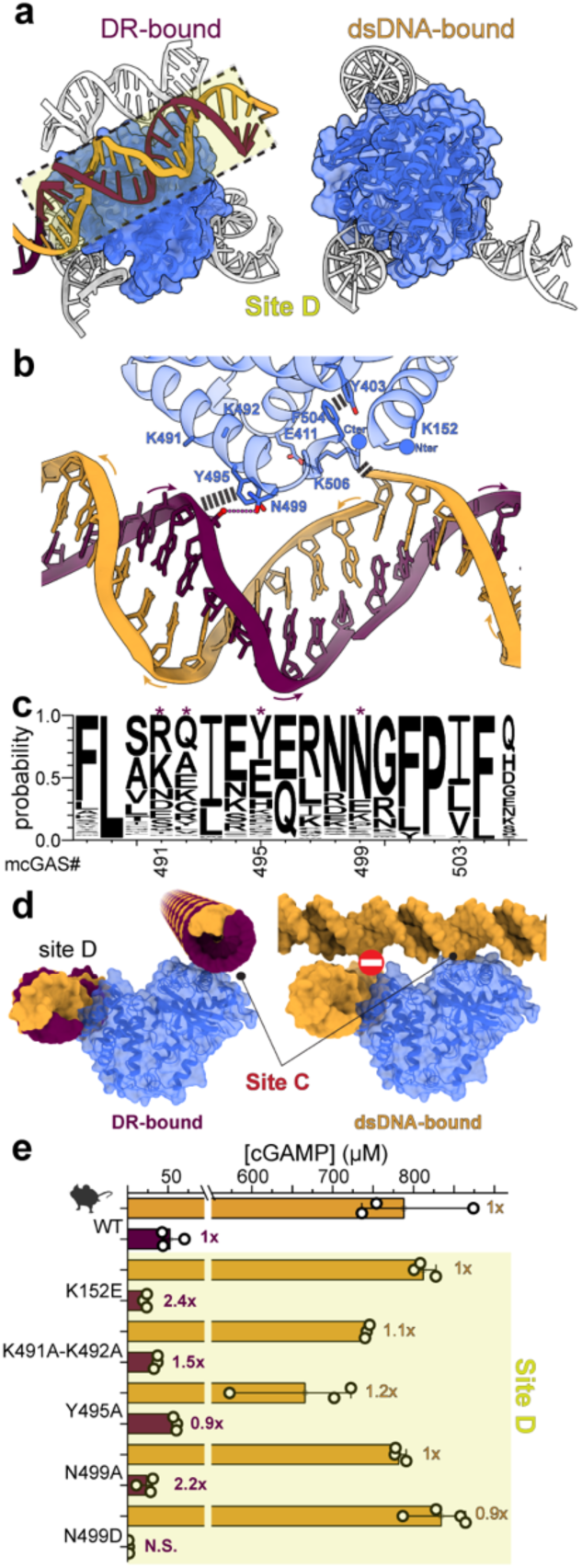
A fourth cGAS site interacts with DNA-RNA hybrid. **a** Overall view of cGAS site D bound to DNA-RNA hybrid (DR) or unoccupied by dsDNA. **b** Zoomed-in view of the binding interface at site D between cGAS and DNA-RNA hybrid. Hydrogen bonds and stacking interactions are shown in magenta dots and black lines, respectively. cGAS residues interacting with the heteroduplex at site D are shown in stick. **c** Sequence logo analysis of cGAS C-terminus interacting with DNA-RNA hybrid bound at site D from 150 metazoan species. Magenta asterisk denotes residues contacting the duplex. **d** Comparison of the trajectory of DNA-RNA hybrid or dsDNA bound at site C and its functional outcome on site D accessibility. **e** Quantification of cGAMP produced by mcGAS variants at site D stimulated by DNA-RNA hybrid (purple) or dsDNA (yellow). N.S. indicates no significant cGAMP detected. Fold change in activity relative to wild type is indicated on top of each bar. n =3 biologically independent samples except for N499D variant where n =4 biologically independent samples.

Site D is exclusively mediated by the C-terminus of cGAS with strong conservation across metazoan (Fig. 4b-c). The aromatic ring of Y495 packs on the RNA backbone while the main chains of D505 and K506 pack on the DNA backbone across the major groove. Y495A had minimal impact on hybrid-mediated cGAS activity suggesting this contact is dispensable (Fig. 4e). N499 forms the only hydrogen bond of this interface with the RNA backbone despite the presence of a positive patch (K491-K492) in proximity of the RNA strand (Fig. 4b). N499A reduced cGAMP production by 2-fold while N499D abolished cGAS activation by hybrids with no impact on dsDNA signaling (Fig. 4b,e, Extended Data Table 1). This highlights the functional importance of site D uniquely for DNA-RNA hybrid activation of cGAS.

### DNA-RNA hybrid recognition by cGAS is under positive evolutionary selection

Since the cGAS family is rapidly evolving with species-specific adaptations and preferences of nucleic acids ^19,28,29^, we assessed if the residues used by mcGAS to sense DNA-RNA hybrids are universal determinants of heteroduplex recognition by metazoan cGAS. mcGAS residues were classified into three categories based on their interaction with one or both duplex: (i) dsDNA-specific; (ii) DNA-RNA hybrid-specific; and (iii) shared between homo- and hetero-duplexes (Fig. 5a-b, Extended Data Table 4). Residues uniquely involved in dsDNA or DNA-RNA hybrid recognition are more conserved compared to those interacting with both homo- and hetero-duplexes (Fig. 5c). On average, cGAS residues contacting dsDNA are more conserved across species relative to other cGAS positions (average conservation score of 4.6 vs 2.7, Fig. 5d), in agreement with the quintessential function of cGAS to monitoring cytosolic dsDNA as a proxy for infection or cellular dysfunction. cGAS residues contacting DNA-RNA hybrids are overall more conserved than other cGAS residues albeit less conserved than those sensing dsDNA (Fig. 5d). This suggests a dominant evolutionary pressure to recognize DNA homoduplexes, while DNA-RNA hybrid recognition by cGAS represents an evolutionary beneficial function that is also positively selected for across metazoans.

**Figure 5.**
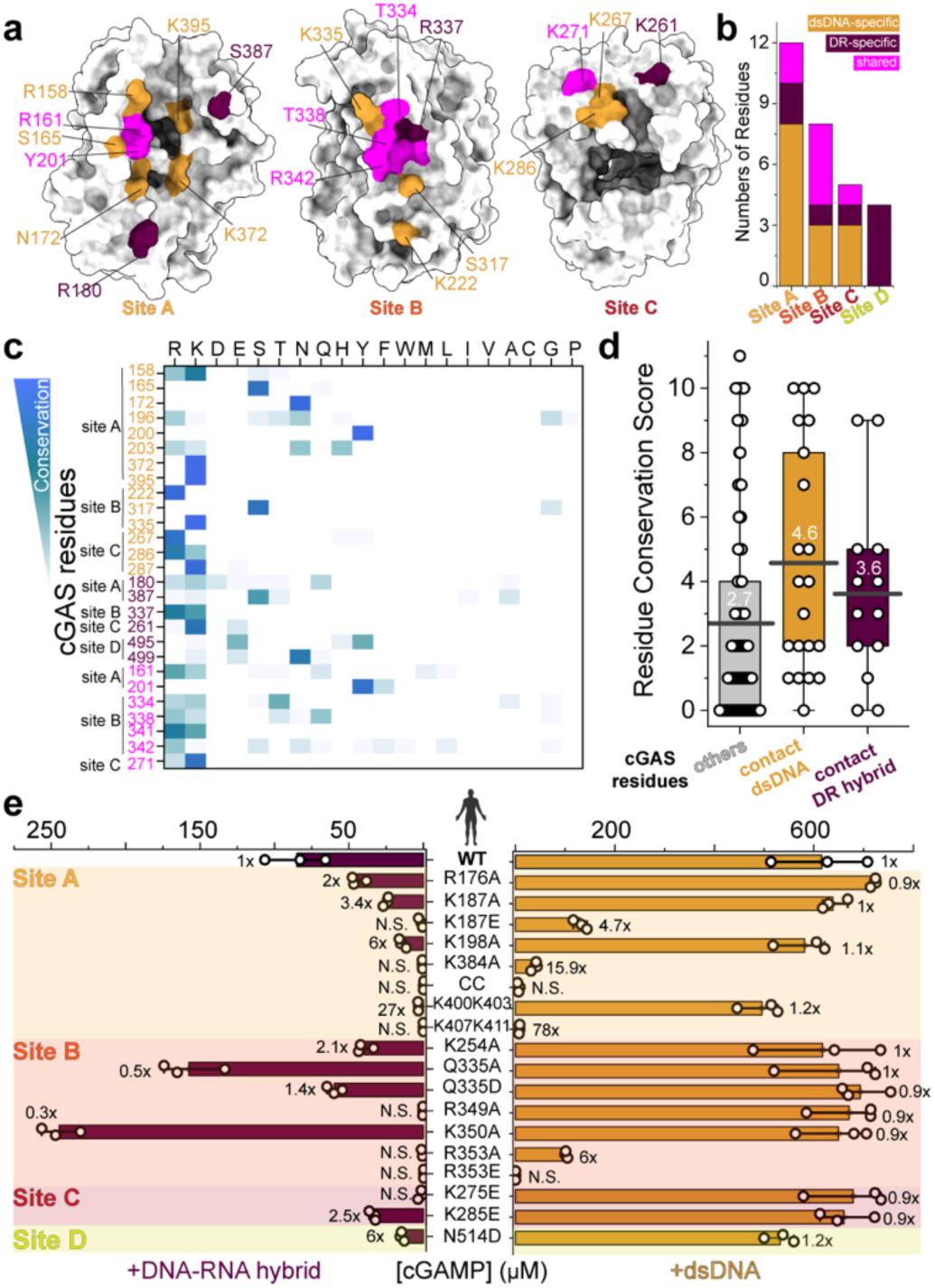
Conservation of cGAS residues interacting with DNA-RNA hybrid and functional outcomes in human cGAS. **a** Surface view of cGAS showing dsDNA-specific, DNA-RNA hybrid-specific or shared residues for binding in yellow, purple and magenta, respectively, at sites A, B or C. **b** Plot of the number of dsDNA- or DNA-RNA hybrid-specific or shared contacts at each cGAS site. **c** Amino acid conservation of each cGAS residue shown in **(a-b)**. **d** Conservation score of cGAS residues contacting dsDNA or DNA-RNA hybrid or not involved in duplex recognition within the NTase domain. **e** Quantification of cGAMP produced by hcGAS variants at sites A, B, C and D stimulated by DNA-RNA hybrid (left, purple) or dsDNA (right yellow). N.S. indicates no significant cGAMP detected. CC, K400K403 and K407K411 denote C396A-C397A, K400A-K403A and K407A-K411A hcGAS variants, respectively. Fold change in activity relative to wild type is indicated on top of each bar. n =3 biologically independent samples.

Given the conservation of the DNA-RNA hybrid binding interface, we tested the predictive ability of this model to identify hcGAS residues required for DNA-RNA hybrid sensing. Structural modeling and sequence alignment suggests hcGAS can accommodate A-form heteroduplexes at all four sites using equivalent residues as seen with mcGAS (Extended Data Fig. 8a-i). Substitutions within site A reduced both dsDNA and DNA-RNA hybrid-mediated hcGAS stimulation (Fig. 5e). In site B, R349A abolished hybrid-mediated hcGAS activity with no impact on dsDNA sensing while the neighboring K350A did not reduce hcGAS activation (Fig. 5e). This highlights the non-redundant function of juxtaposed polar residues and the specificity of the DNA-RNA hybrid recognition interface of hcGAS. In site C, K275E uniquely blocked hcGAS stimulation by heteroduplexes (Fig. 5e), while N514D at site D reduced by 6-fold hcGAS activation by heteroduplexes. The functional impact of R349A in hcGAS recapitulates the effect seen with the equivalent R337A in mcGAS (Fig. 3j) yet N514D had a milder effect compared to the equivalent N499D in mcGAS. This highlights that hcGAS and mcGAS share a similar mechanism for stimulation by DNA-RNA hybrids, converging on the use of four binding interfaces (sites A, B, C and D) but with species-specific adaptations to tune their responsiveness to heteroduplexes.

Since cGAS is activated by DNA-RNA hybrids in UWB1 ovarian cancer cell lines^12^ and site D is involved in the selective sensing of heteroduplexes by hcGAS, we looked if site D is prone to substitutions in cancer patients. Out of 88 cGAS missense mutations found in cancers, ten located at site D with five of them predicted to be in proximity of the DNA-RNA hybrid (<15

Å away, Extended Data Fig. 8j and Extended Data Table 5). To test the functional outcome of these five tumor-associated cGAS variants, we measured their activation by dsDNA and DNA-RNA hybrid in vitro (Extended Data Fig. 8k, Extended Data Table 1). G161R and R423T had no significant impact on cGAS activity while R476G, R499I and F503I selectively reduced DNA-RNA hybrid-stimulated cGAS activation by 5-, 8- and 2-fold, respectively, with no impact on dsDNA sensing (Extended Data Fig. 8k), reminiscent of the functional outcome of N514D. This suggests that cGAS substitutions at site D found in cancers can disrupt heteroduplex recognition by cGAS potentially to reduce or suppress a cGAS-dependent anti-cancer immune response.

### Sensing of DNA-RNA hybrids by cGAS can be selectively abolished in cells while maintaining dsDNA-mediated immune signaling

To further probe the biological relevance of the newly uncovered site D for cGAS activation by DNA-RNA hybrids and to test the possibility of separating between homo- and heteroduplex-mediated cGAS activation in cellulo, we generated human THP-1 monocyte cells lacking endogenous cGAS but stably expressing a doxycycline (Dox)-inducible human or mouse cGAS and monitored their ability to respond to exogenous dsDNA or DNA-RNA hybrid (Extended Data Fig. 9). We focused on cGAS variants that showed the strongest impact on cGAS activation by heteroduplexes while maintaining wildtype-like dsDNA sensing in vitro (Fig. 3j, 4e and 5e). The transfection of a heteroduplex triggered the phosphorylation of both STING and the Interferon Regulatory Factor 3 (IRF3) only in the presence of WT hcGAS or mcGAS (Fig. 6a,c and Extended Data Fig. 9), suggesting that cGAS is the dominant immune sensor of DNA-RNA hybrids in THP-1 cells^15^. Transfection of dsDNA induced the phosphorylation of STING and IRF3, with the former dependent on cGAS expression while pIRF3 was mediated by a cGAS-independent signaling (Extended Data Fig. 9).

**Figure 6.**
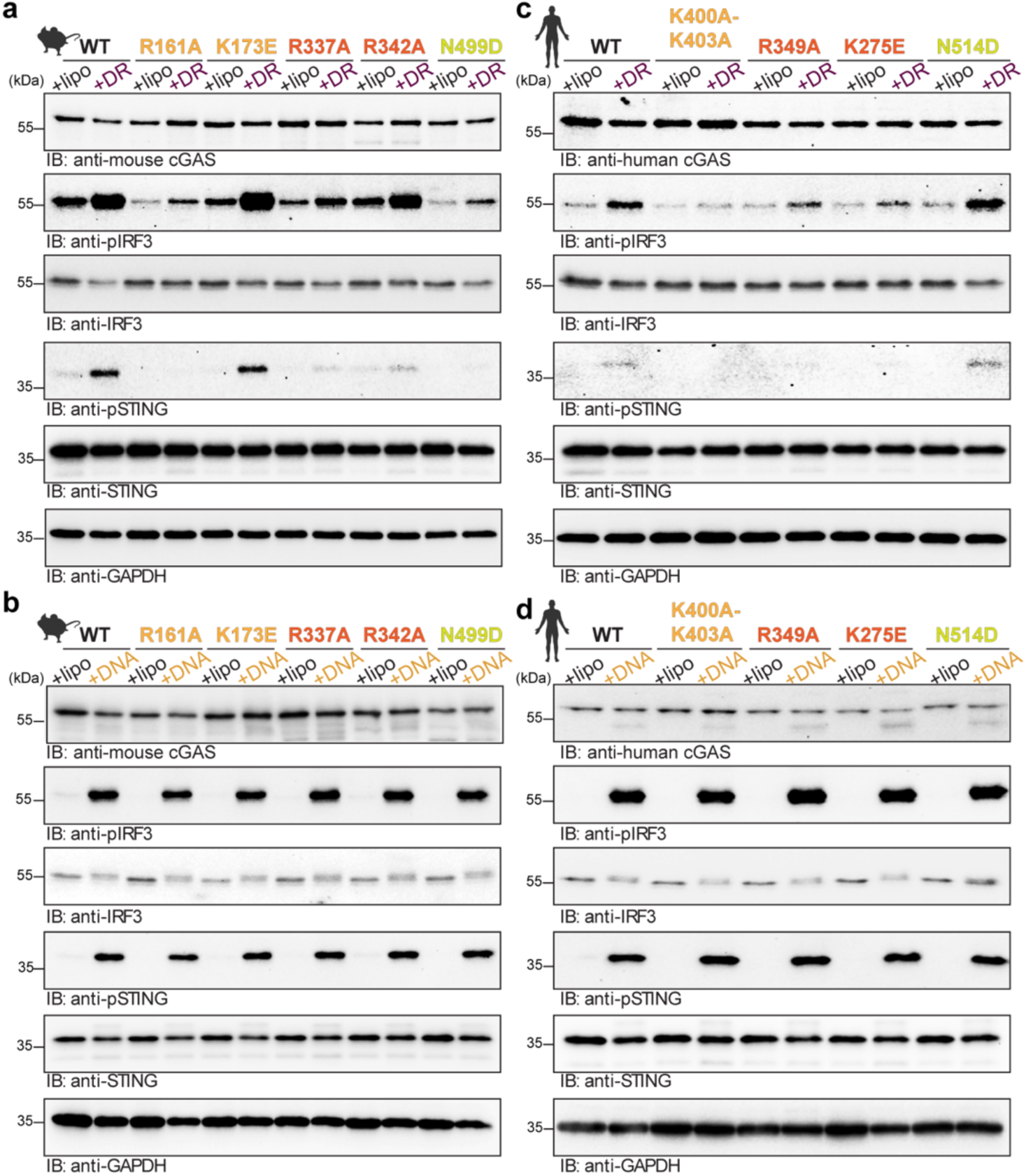
Structure-guided design of cGAS variants with separation of function between dsDNA and DNA-RNA hybrid stimulation in cells. **(a-b)** Immunoblot analysis of STING and IRF3 phosphorylation levels after inducing the expression of mcGAS wildtype and variants with doxycycline in THP-1 cells in the presence of transfected DNA-RNA hybrids or dsDNA, respectively. The expressed cGAS variants are shown on top with yellow, orange and green indicating variants in sites A, B or D, respectively. GAPDH was used as a loading control. n =3 biologically independent samples. (c-d) Immunoblot analysis of STING and IRF3 phosphorylation levels after inducing the expression of hcGAS wildtype and variants with doxycycline in THP-1 cells in the presence of transfected DNA-RNA hybrids or dsDNA, respectively. The expressed cGAS variants are shown on top with yellow, orange, red, and green indicating variants in sites A, B, C or D, respectively. GAPDH was used as a loading control. n =3 biologically independent samples.

Contrasting with WT mcGAS, the expression of mcGAS R161A (site A) or N499D (site D) variants failed to mount an immune response in the presence of exogenous DNA-RNA hybrids yet successfully induced dsDNA-mediated STING phosphorylation (Fig. 6a,b). This suggests that mcGAS R161A and N499D variants are not activated by DNA-RNA hybrids in cells but retain wildtype-like responsiveness to dsDNA as seen in vitro (Fig. 3j and 4e). This further highlights the importance of site D specifically for cGAS activation by heteroduplexes in cellulo. Disrupting the site B interface with R337A and R342A substitutions had no impact on dsDNA sensing but reduced the levels of STING and IRF3 phosphorylation induced by exogenous DNA-RNA hybrids relative to WT mcGAS in cells (Fig. 6a,b), recapitulating the in vitro pattern. The K173E substitution blocked mcGAS activation by heteroduplexes in vitro yet showed no impact on dsDNA and DNA-RNA hybrid sensing in cells (Fig. 6a,b), suggesting some differences between the requirements for cGAS activation by heteroduplexes in vitro and in cells, as previously seen for dsDNA^20,33,34^. In the context of hcGAS, K400A-K403A, R349A and K275E substitutions that disrupt sites A, B and C, respectively, blocked cGAS activation by DNA-RNA hybrids without impacting dsDNA sensing in cells (Fig. 6c,d). This observation corroborates the importance of all three sites for hcGAS stimulation by heteroduplexes in cells and phenocopies the functional outcome measured in vitro (Fig. 5e). Lastly, cells expressing hcGAS N514D variant in site D induced wildtype-like levels of STING and IRF3 phosphorylation in response to transfected dsDNA and DNA-RNA hybrid (Fig. 6c,d), in agreement with the ability of this variant to produce cGAMP in vitro (Fig 5e). Since the equivalent N499D substitution in mcGAS abolished DNA-RNA hybrid sensing both in vitro and in cellulo, it seems site D shows species-specific requirements for cGAS stimulation by heteroduplexes.

Combined, these efforts highlight the role of all four cGAS sites to sense immunogenic DNA-RNA hybrids to mount an immune response in cellulo. Several cGAS variants were irresponsive to DNA-RNA hybrids in cells yet showed wildtype-like stimulation by dsDNA, matching the measured pattern in vitro, and represent ideal molecular tools to distinguish between dsDNA- and DNA-RNA hybrid-mediated cGAS activation pathways.

## Discussion

DNA-RNA hybrid recognition by cGAS relies on multivalent interactions involving four distinct binding sites with three known to engage with dsDNA. The binding of dsDNA at all three sites on cGAS induces higher-order assemblies leading to phase separation in vitro and in cells^18,34–37^. These cGAS condensates quickly transition from a liquid-liquid state to a gel-like state^35,36^ and increase the concentration of enzyme and substrates^35,36^, such as ATP and GTP, and protect immunogenic dsDNA from nuclease degradation^34^, thus amplifying cGAS immune signaling. DNA-RNA hybrids also trigger the formation of cGAS droplets, yet these condensates remain liquid-like^36^. It is possible that the selective occupancy of the fourth site (site D) by a heteroduplex drives a distinct higher-order assembly relative to dsDNA, leading to cGAS condensates with different properties of gelation. cGAS site D does not contact dsDNA but overlaps with a minimal degron motif previously identified to bind to the substrate recognition subunit SPSB3 of the ubiquitin ligase complex ^38^ (Extended Data Fig. 10a-e). This degron motif acts as a degradation signal leading to the ubiquitylation of nuclear cGAS and its subsequent degradation in cycling cells. Both SPSB3 and site D-bound DNA-RNA hybrid compete for the same cGAS interface (Extended Data fig. 10c-e). This suggests that nuclear DNA-RNA hybrids, such as those found within R-loops, might prevent binding of SPSB3 to cGAS, thereby regulating cGAS protein stability. Thus, the cGAS C-terminus evolved as a multifunctional binding platform to engage with heteroduplexes and the ubiquitin proteasomal machinery.

All four cGAS sites are required for DNA-RNA hybrid-dependent cGAS signaling as evidenced by mutagenesis analyses (Fig. 3j, 4e, 5e). Known DNA- and protein-binding interfaces on the cGAS surface are repurposed to engage with heteroduplexes, requiring only minor evolutionary adaptations at these four cGAS sites to accommodate DNA-RNA hybrid recognition. Instead of evolving a completely separate surface specific for heteroduplexes, the combination of pre-existing interfaces with overlapping functions efficiently increases the repertoire of binders to cGAS without the need for extensive protein evolution. This might represent a common strategy wherein the same protein surfaces, and the combination of multiple binding sites, are used to recognize two distinct immunogenic molecules to increase the functionality of immune sensors. For instance, activation of the Toll-like receptor 3 (TLR3) by dsRNA and DNA-RNA hybrid might rely on an overlapping interface used to recognize both duplexes ^12,39^, similar to cGAS. In contrast, the 2ʹ-5ʹ-oligoadenylate synthetase 1 (OAS1) is an immune sensor that is selectively activated by A-form dsRNA yet shares a similar fold with cGAS^26,29,40,41^ (RMSD of 1.3 Å). OAS1 is believed to bind dsRNA using a singular interface equivalent to the cGAS site A with a long spine that re-organizes the activation loop^26,41^. Despite these similarities, cGAS and OAS1 bind A-form duplexes in different modes with a declination angle of 40° (Extended Data Fig. 10f). This difference in A-form recognition is driven by the zinc thumb, uniquely found in cGAS, that sterically hinders the binding of an A-form duplex to cGAS in the same position as OAS1 (Extended Data Fig. 10f). In fact, cGAS-like receptors that selectively sense dsRNA also lack the zinc thumb suggesting they might share a mechanism closest to OAS1 for A-form duplex recognition^42,43^. OAS1 activation is highly selective for dsRNA likely because OAS1 tracks several 2ʹ-OH unique to the ribose on both strands of the duplex using a singular interface (Extended Data Fig. 10g). In contrast, cGAS is activated by both dsDNA and DNA-RNA hybrids by combining multiple recognition interfaces to track the phosphate backbone of duplexes with the zinc thumb acting as a ruler. Such mode of heteroduplex recognition by cGAS highlights how multivalency can expand specificity.

The observation that machine learning algorithms could not accurately predict the binding mode of the heteroduplex to cGAS likely stems from the limited number of experimentally determined structures with DNA-RNA hybrids and the absence of structures for the same protein bound to A- and B-form duplexes in the training dataset. AlphaFold 3 predicted cGAS binding would induce a conformational switch from A- to B-form helical geometry, yet the heteroduplex binds in the A-form with no noticeable distortion compared to free DNA-RNA hybrid (Extended Data Fig. 10h). This suggests that cGAS does not induce conformational changes in the heteroduplex and instead can accommodate both A- or B-form duplexes using similar interfaces. From this perspective, cGAS binding to the DNA-RNA hybrid is reminiscent of the monoclonal S9.6 antibody and the hybrid binding domain (HBD) of RNase H1, where the A-form DNA-RNA hybrid is recognized without remodeling the duplex ^44,45^ (Extended Data Fig. 10i,l). Whereas the S9.6 antibody and the HBD interact with three consecutive 2ʹ-hydroxyl groups on the RNA strand, cGAS relies almost exclusively on backbone interactions to track groove widths. This contrasts with the distortion of the DNA strand upon recognition of heteroduplexes by the catalytic domain of RNase H enzymes ^46,47^ (Extended Data Fig. 10j-k), revealing distinct mechanisms for hybrid recognition by proteins. First discovered as a B-form DNA-binding protein, the observation that cGAS binds directly an A-form heteroduplex is likely a shared feature with other DNA-binding proteins known to engage with RNA or R-loops, whereby analogous A-form nucleic acid structures are recognized without necessarily inducing a B-like conformation.

dsDNA and DNA-RNA hybrid induce conformational changes in the cGAS activation loop by either breaking the helical spine or clashing with the loop, respectively, with the former promoting stronger signaling. This highlights that different pathways exist to activate cGAS and illustrates that dsDNA-specific determinants are not the only drivers of cGAS evolution. Despite the differences between the active site alterations induced by dsDNA and DNA-RNA hybrid binding, the RU.521 drug inhibits cGAS activation by both types of duplexes in cells^12,48^. This suggests RU.521 might be a pan-inhibitor and raises the possibility that small molecule inhibitors might be either (1) agnostic or (2) selectively target and distinguish between dsDNA- or DNA-

RNA hybrid-mediated reorganization of cGAS enzymatic pocket. The observation that single substitutions of mcGAS and hcGAS readily abolished DNA-RNA hybrid sensing with no impact on dsDNA-mediated activation in vitro and in cellulo suggests some selective advantage to maintaining the dual responsiveness of cGAS to both DNA homo- and hetero-duplexes. Such cGAS dual functionality comes at the cost of sub-optimal signaling by DNA-RNA hybrids, as seen with T338A in mcGAS and K350A in hcGAS substitutions increasing activation by heteroduplexes by 2.3- to 2.9-fold, respectively (Fig. 3j, 5e). Several tumor-associated mutations in cGAS selectively reduced cGAS activation by DNA-RNA hybrids with no impact on dsDNA sensing (Extended Data Fig. 8k) suggesting some selective pressure of cancer cells to suppress heteroduplex-mediated immune signaling. Cancer cells are prone to elevated global transcriptional activity that can increase R-loop levels which in turn can cause the accumulation of cytosolic DNA-RNA hybrids, ultimately activating a cGAS-dependent anti-cancer immune response. In fact, DNA-RNA hybrid stimulated cGAS activation leads to apoptosis in ovarian cancer cells^12^. Hence, the ability of cGAS to sense both dsDNA and DNA-RNA hybrid increases cGAS functionality to surveil cell state by monitoring two immunogenic cues that can be produced by non-overlapping cellular stresses. Such dual sensing mechanism is especially beneficial for sensors of cellular stress by expanding their repertoire of detection. It is also possible that the recognition of DNA-RNA hybrids by cGAS might tune dsDNA-mediated cGAS activity, for instance by lowering its threshold of activation or keeping cGAS ‘on alert’ by increasing its basal activity reminiscent of the effect of cellular RNA and DNA damage previously reported^37,49^. Beyond the potential evolutionary benefits of cGAS acting as a dual logic gate processing two distinct nucleic acid inputs, substitutions such as R161A or N499D in mcGAS and K400A-K403A or R349A in hcGAS abolished DNA-RNA hybrid-mediated activation but not dsDNA sensing in vitro and in cells, effectively decoupling cGAS dual functionality. Such variants can be leveraged as molecular tools to distinguish between distinct cGAS activators in complex biological settings or for synthetic biology. This further suggests that such separation of function is likely applicable to an expanding number of R-loop binding proteins with dual nucleic acid specificity ^50–54^.

## Material and methods

### Protein purification

Gene inserts coding for the catalytic domain of human (residues 158-522) and mouse (residues 147-507) cGAS were codon optimized and cloned into a pET-15b vector with an N-terminal his6 tag and a SUMO fusion tag followed by a Tobacco Etch Virus (TEV) cleavage site. All proteins were expressed using BL21-CodonPlus(DE3)-RIL cells (Agilent) in LB media and induced at a 600 nm optical density (OD600) of 0.6 with 1 mM isopropyl-ß-D-1-thiogalactopyranoside (IPTG) overnight at 20°C. Cell pellet was dissolved in 25 mM Tris-HCl pH 7.5, 1 M sodium chloride, 10% v/v glycerol, 15 mM imidazole and 10 mM beta-mercaptoethanol with 1 mM phenylmethylsulfonyl fluoride. Cell lysis was performed by freeze-thaw and sonication followed by centrifugation for 1 hour at 20,000 g at 4°C. The supernatant was recovered, filtered with a 0.22 µm filter and loaded on a HisTrap HP affinity (Cytiva) column connected to an AKTA Pure (Cytiva). The column was washed with 25 mM Tris-HCl pH 7.5, 1 M sodium chloride, 10% v/v glycerol, and 15 mM imidazole to remove non-specific binders before elution of the tagged protein with 25 mM Tris-HCl pH 7.5, 200 mM sodium chloride, 10% v/v glycerol, and 250 mM imidazole. At this stage, the purification of human and mouse cGAS differed. Human cGAS (hcGAS) was dialyzed overnight in 25 mM Tris-HCl pH 7.5, 200 mM sodium chloride and 10 mM beta-mercaptoethanol in the presence of TEV protease at 4°C, followed by a subtractive HisTrap HP affinity step to recover untagged protein. The protein was dialyzed for two hours in 25 mM Tris-HCl pH 7.5 and 50 mM sodium chloride at 4°C and further purified on a HiTrap Heparin HP (Cytiva). The protein was recovered with a linear gradient from 25 mM Tris-HCl pH 7.5 and 50 mM sodium chloride to 25 mM Tris-HCl pH 7.5 and 1 M sodium chloride. Fractions containing hcGAS were concentrated and purified by size exclusion chromatography on a Superdex 200 Increase 10/300 GL (Cytiva) equilibrated in 25 mM Tris-HCl pH 7.5, 250 mM NaCl, 10% v/v glycerol, 1 mM dithiothreitol and 1 mM magnesium chloride. In contrast to hcGAS, mouse cGAS (mcGAS) was purified by heparin prior to tag cleavage. mcGAS was dialyzed for two hours against 25 mM Tris-HCl pH 7.5 and 50 mM sodium chloride at 4°C, followed by HiTrap Heparin HP (Cytiva). The protein was recovered with a linear gradient from 25 mM Tris-HCl pH 7.5 and 50 mM sodium chloride to 25 mM Tris-HCl pH 7.5 and 1 M sodium chloride. Fractions containing mcGAS were pooled and dialyzed overnight in 25 mM Tris-HCl pH 7.5, 200 mM sodium chloride and 10 mM beta-mercaptoethanol in the presence of TEV protease at 4°C, followed by a subtractive HisTrap HP affinity step. The untagged protein was concentrated and further purified by size exclusion chromatography on a Superdex 200 Increase 10/300 GL (Cytiva) equilibrated in 25 mM Tris-HCl pH 7.5, 150 mM NaCl, 10% v/v glycerol, 1 mM dithiothreitol and 1 mM magnesium chloride. hcGAS and mcGAS variants were purified as described above and all proteins showed purities >99% as judged by SDS-PAGE. Mutagenesis was performed using the QuikChange Lightning Site- or Multi Site-Directed Mutagenesis Kit (Agilent).

### Oligonucleotides

All DNA and RNA oligonucleotides were purchased from Integrated DNA Technologies (IDT). Double-stranded DNA, double-stranded RNA and DNA-RNA hybrids were annealed in 25 mM Tris-HCl pH 7.5 and 100 mM NaCl. The complementary oligonucleotides were mixed at equal molar ratio, heated to 90°C for 3 min followed by slow cooling to 65°C with a ramp of −1°C per min. At 65°C, 1 mM magnesium chloride was added, and the sample was cooled to 10°C with a ramp of −1°C per min. Duplex formation was confirmed on a non-denaturing PAGE.

### Co-crystal structure determination

To facilitate crystallization, we removed the flexible N-terminus of cGAS dispensable for nucleic acid binding and activation ^18–26^. Mouse cGAS spanning residues 147-507 was mixed with an 18-base pair DNA-RNA hybrid at a ratio of 1.1:1 in 25 mM Tris pH 7.5, 150 mM NaCl, 1 mM magnesium chloride and 1 mM dithiothreitol. The RNA sequence was 5ʹ-AAUUGCCGAAGACGAACU-3ʹ and the DNA sequence was 5ʹ-AGTTCGTCTTCGGCAATT-3ʹ. 1 µL of the reconstituted complex was directly mixed with 1 µL of the reservoir solution composed of 0.1 M Bis-Tris pH 6.5 and 20% w/v polyethylene glycol (PEG) 1,500. Crystals were grown by hanging drop at 20°C for 7 days and flash frozen in liquid nitrogen. 30% v/v ethylene glycol was added to to the reservoir as a cryoprotectant. X-ray diffraction data were collected at NSLS-II at the Brookhaven National Laboratory on beamline 19-ID under a flow of liquid nitrogen and at a wavelength of 1 Å. The data were indexed and scaled using autoPROC ^55^ and the phases were solved by molecular replacement using Phaser with an initial model containing a single cGAS subunit from PDB 4K8V ^25^ with an 18-bp ideal dsRNA generated in Coot. The model was further refined using Phenix ^56^ and iterative rounds of model building were done in Coot ^57^.

### Structural, conservation, and tumor-associated mutational analyses

Helical parameters for dsDNA and DNA-RNA hybrids were calculated from structural models using DSSR ^58^. Buried surface areas were calculated using ePISA http://www.ebi.ac.uk/pdbe/prot_int/pistart.html ^59^. All structural figures were generated in ChimeraX ^60^. cGAS sites B, C and D were visualized from contacts with molecules from the asymmetric unit reminiscent to previous reports on dsDNA ^18,22^. For primary sequence conservation analysis, Consurf was used to generate an initial multiple sequence alignment (MSA) composed of 150 sequences ^61^. These sequences were then analyzed in Jalview to determine the conservation annotation of each residue within the catalytic domain of cGAS ^62^. This annotation quantifies the conservation of physicochemical properties such as charge, hydrophobicity etc, and a higher score indicates greater conservation of physicochemical properties at this position. The sequence logo analysis was done WebLogo 3^63^, using the online server https://weblogo.threeplusone.com. The surface area of the cavity in the active site was calculated with CASTpFold ^64^, using the online server https://cfold.bme.uic.edu/castpfold/. Structural prediction of cGAS bound to dsDNA or DNA-RNA hybrid was performed with the AlphaFold 3 using the online server ^32^. To identify tumor-associated mutations in cGAS, we mined all deposited missense mutations found in the *MB21D1* gene coding for cGAS in the Cancer Genome Atlas Program (TCGA) at https://portal.gdc.cancer.gov/genes/ENSG00000164430 and the ClinVar at https://www.ncbi.nlm.nih.gov/clinvar/search/?gene=cgas&assembly=GRCh38 databases both accessed in June 2026.

### Quantification of cGAS enzymatic activity in vitro

All in vitro enzymatic activities were performed with 5 µM of cGAS in 25 mM Tris-HCl pH 7.5, 25 mM potassium chloride, 10 mM magnesium chloride and 5 mM dithiothreitol in the presence of 2 mM ATP and GTP. Basal cGAS activity levels were measured in the absence of nucleic acids. To measure the impact of nucleic acids on cGAS activity, 5 µM of 50-bp dsDNA, dsRNA or DNA-RNA hybrids were added. All reactions were incubated at 37°C for 30 min. The DNA-RNA hybrid was prepared by annealing the below sequences: RNA 5ʹ-GUUGUAAAGAAGGUCAAUAUUGUACCAAACUUGAUGGAAAAGAACAACGU-3ʹ and DNA 5ʹ-ACGTTGTTCTTTTCCATCAAGTTTGGTACAATATTGACCTTCTTTACAAC-3ʹ and the same sequences were used for dsDNA and dsRNA duplex preparation. All reactions were quenched with 25 mM ethylenediaminetetraacetic acid (EDTA) pH 8 prior to processing for mass spectrometry (MS) quantification of the produced cyclic GMP-AMP (cGAMP). All measurements were done at least in triplicates by measuring distinct samples. A ^13^C-^15^N-istopically labelled cGAMP was used as an internal standard for MS analysis and was prepared in-house using 5 µM of mouse cGAS incubated with 5 uM of 50-bp dsDNA, 2 mM GTP and ^13^C-^15^N-labelled ATP (MedChemExpress HY-150709S1).

### Liquid Chromatography–Mass Spectrometry (LC–MS) Quantification of cGAMP

cGAMP concentrations were quantified by LC–MS following dilution of samples in 10% v/v acetonitrile containing 0.2% (v/v) ammonium hydroxide. An isotopically labeled internal standard (^13^C-^15^N -cGAMP) was added to each sample prior to analysis at a level of 0.273 pmol per 10-µL injection. Chromatographic separation was performed on an Agilent 1290 LC system using a Hypercarb column (2.1 × 100 mm, 3 µm; Thermo Scientific) equipped with an AdvancedBio Peptide Mapping guard column (2.1 × 5 mm, 2.7 µm; Agilent). Mobile phase A consisted of 10% v/v acetonitrile with 0.2% ammonium hydroxide, and mobile phase B consisted of 90% v/v acetonitrile with 0.2% ammonium hydroxide. The gradient program was as follows: 0–2 min, 100% A; 2–4 min, 60% A; 4–6 min, 5% A; and 6.1–10 min, 100% A. The column temperature was maintained at 35 °C. The flow rate was 0.4 mL min⁻¹, and the injection volume was 10 µL.

Mass spectrometric detection was performed on a TSQ Altis triple quadrupole mass spectrometer (Thermo Fisher Scientific) operated in positive electrospray ionization mode. Quantification was carried out using selected reaction monitoring (SRM) with the following optimized transitions: cGAMP (m/z 675 → 136, CE 33.2 V; 152, CE 29.2 V; 476, CE 27.2 V; 524, CE 17.2 V) and ^13^C-^15^N cGAMP (m/z 690 → 146, CE 33.2 V; 152, CE 29.2 V; 491, CE 27.2 V; 539, CE 17.2 V).

Instrument parameters were as follows: spray voltage, 3.5 kV; sheath gas, 35 arb; auxiliary gas, 7 arb; sweep gas, 0 arb; ion transfer tube temperature, 325 °C; vaporizer temperature, 350 °C; dwell time, 100 ms; Q1 resolution, 0.7 FWHM; Q3 resolution, 1.2 FWHM; and collision gas pressure, 1.5 mTorr.

Mass spectrometric analysis was also performed on an Agilent 6495D triple quadrupole LC/MS system (Agilent Technologies) operated in positive electrospray ionization mode using dynamic multiple reaction monitoring (dMRM). The optimized transitions were as follows: cGAMP (m/z 675 → 136, CE 34 V; 152, CE 32 V; 476, CE 28 V; 524, CE 20 V) and ^13^C-^15^N -cGAMP (m/z 690 → 146, CE 34 V; 152, CE 32 V; 491, CE 28 V; 539, CE 20 V). Instrument settings included: fragmentor voltage, 166 V; average dwell time, 60.42 ms; gas flow, 17 L min⁻¹; gas temperature, 150 °C; nebulizer pressure, 20 psi; sheath gas flow, 10 L min⁻¹; sheath gas temperature, 200 °C; capillary voltage, 3500 V; and nozzle voltage, 1000 V.

Data acquisition and analysis were performed using Skyline software. Calibration curves were generated from six standards spanning 0.012–200 pmol by plotting the peak-area ratio of cGAMP to ^13^C-^15^N-cGAMP versus analyte concentration, yielding coefficients of determination (R²) greater than 0.99.

### Affinity measurement by biolayer interferometry (BLI)

Biolayer interferometry was carried out on an Octet Sartorius R8 system. Prior to each run, streptavidin (SA) biosensors were hydrated with binding buffer composed of 25 mM Tris pH 7.5, 150 mM NaCl, and 0.05% v/v Tween 20 for 1 hour at room temperature. Assays were performed in triplicate using flat black-bottom 96-well plates, with each well consisting of 200 µL of buffer, ligand, or analyte solution arranged by columns. Columns 1, 3 and 5 contained binding buffer for baseline measurements; column 2 contained the ligand solution (100 nM of biotinylated duplex) for sensor loading; column 4 contained the analyte solution (hcGAS). The analyte was serially diluted by a factor of two into the wells of column 4 with a starting concentration of 600 nM. The SA biosensors were transferred from column 1 for baseline, to column 2 for ligand loading, to column 3 for a second baseline, to column 4 for analyte association and to column 5 for dissociation. Association time was 130, 75 and 70 seconds for dsDNA, DNA-RNA hybrid and dsRNA, respectively. Dissociation time was 680 seconds for dsDNA and 220 seconds for both DNA-RNA hybrid and dsRNA. All measurements were done at 30°C and 1000 rpm shaking speed. Data analysis was carried out using the Octet Custom Data Analysis software provided by the manufacturer. Potential nonspecific binding was corrected using a sensor without bound ligand. Each sensorgram set was globally fit using the heterogenous ligand binding model. Kinetic parameters (*k_on_, k_off_*) and kinetics-derived *K*_d_ (*k_off_/k_on_*) are in Supplementary Table 2. A global *K*_d_ was derived by averaging both kinetics-derived *K*_d1_ and *K*_d2_. Binding assays were performed in triplicates for each ligand by measuring distinct samples.

### Cell culture

Human cGAS knockout THP-1 monocyte-like cells (THP1-Dual™ KO-cGAS Cells, Invivogen) were grown in suspension in RPMI 1640 (Corning, 10-041-cv) supplemented with 10% v/v heat inactivated Fetal Bovine Serum (Hi FBS), 1X penicillin-streptomycin (30-002-cl, Corning), Normocin (100 μg/mL, Invivogen), and maintained by selection pressure by adding 10 μg/mL of Blasticidin and 100 μg/mL of Zeocin® to the growth medium every other passage. The THP-1 cells containing a stable doxycycline-inducible human and mouse cGAS gene were cultured in RPMI 1640 (Corning, 10-041-cv) supplemented with 10% v/v HI FBS, 1X penicillin-streptomycin, Normocin (100 μg/mL, Invivogen), G418 (800 ug/mL) and puromycin (1 μg/mL). GP2-293 packaging cell lines (Takara Bio USA) were maintained in 90% v/v Dulbecco’s Modified Eagle’s Medium (DMEM) with high glucose (4.5 g/L), 4 mM L-glutamine, and sodium bicarbonate (Sigma-Aldrich, D5796) with the addition of 10% v/v heat inactivated Fetal Bovine Serum (FBS) and 1X penicillin-streptomycin. All cell cultures were kept at 37°C and 5% CO_2_.

### Generation of cell lines with stable Doxycycline-inducible gene expression

All hcGAS and mcGAS variants were generated by site directed mutagenesis (QuikChange Lightning Site- or Multi Site-Directed Mutagenesis Kit, Agilent) using as template the human or mouse wildtype cGAS in pRetro-TRE3G vector (Takara Bio USA). pTRE3G-mouse cGAS-HA was a gift from Jonathan Kagan (Addgene plasmid# 186875; http://n2t.net/addgene:186875; RRID:Addgene_186875) and pTRE3G-human cGAS-HA was a gift from Jonathan Kagan (Addgene plasmid# 186842; http://n2t.net/addgene:186842; RRID:Addgene_186842)^28^. To generate retroviral particles used to infect and integrate the transgenes into target THP-1 cells, GP2-293 packaging cells (Takara Bio USA) were co-transfected with the Retro-X universal packaging vector pVSV-G (Takara Bio USA) along with the transgene in the pRetro-TRE3G vector using Xfect (Takara Bio USA). 2.5 μg of both plasmids were co-transfected into one well of a 6-well plate containing GP2-293 cells at 60% to 80% confluency. The medium was changed after 16 hours post-transfection and cells were grown for an additional 24 hours prior to harvesting retrovirus from the medium by centrifugation at 500 g for 10 min to remove cellular debris.

To generate THP-1 cells stably expressing a Dox-inducible hcGAS or mcGAS, THP1-Dual™ KO-cGAS cells were sequentially transduced using the Retro-X Tet-on 3G Inducible Expression System (Takara Bio USA). THP1-Dual™ KO-cGAS cells were first transduced with RetroX-Tet3G retrovirus and selected using G418. Six single-cell clones were isolated and tested for inducibility with the clone showing the strongest Dox-inducible expression of a GFP-reporter vector kept. That single-cell clone was next transduced with the RetroX-TRE3G-cGAS variants retroviruses and selected using puromycin and G418. The resulting puromycin-resistant THP-1 cells were used for each experiment.

### Generation of DNA-RNA hybrid for transfection and stimulation of THP-1 cells

DNA-RNA hybrid was prepared by annealing an equal amount of synthetic poly(dT) (250 ng/μL, Sigma P6905) with poly(rA) (250 ng/μL, Sigma P9403) in 10 mM Tris-HCl pH 7.6, 50 mM NaCl, 1 mM EDTA) as previously reported^15^. The mixture was heated at 90°C for 3 min followed by slow cooling to 65°C with a ramp of −1°C per 30 sec to reach 21°C. poly(rA):poly(dT) duplex formation was confirmed on an 1.5% w/v agarose gel stained with ethidium bromide. Two million THP-1 cells were plated per well of a 6-well plate or half a million cells were plated per well of a 24-well plate. Cells were differentiated with the addition of 50 ng/mL of phorbol 12-myrstate 13-acetate (PMA) (MedChemExpress) for 48 hours. After differentiation, cells were simultaneously treated with 1 μg/mL of Doxycycline (Dox) and transfected with Lipofectamine 3000 (ThermoFisher) and 1 μg/mL of poly(rA):poly(dT) or 0.5 μg/mL of poly(dA:dT) as dsDNA (Invivogen). Cells were incubated for 8 to 9 hours with the transfected nucleic acids prior to cell recovery and lysis for Western analysis. As negative control, cells were treated with Lipofectamine 3000 in the absence of nucleic acid for the same time.

### Western blotting

Two million THP-1 cells were plated to each well of a 6-well plate. After treatment, cells were lysed in RIPA buffer (Millipore, 20-188) supplemented with cOmplete™ Mini Protease Inhibitor Cocktail (Roche, 11836153001) and 2 mM sodium orthovanadate (Na_3_VO_4_, Sigma) heat activated. Total protein concentration was measured using Pierce BCA Protein Assay (ThermoFisher Scientific, 23225). Protein samples were mixed with Laemmli sample buffer, boiled at 95°C for 5 min and 40 μg protein per sample was loaded on a 10% v/v SDS polyacrylamide gel. Proteins were then transferred to a PVDF membrane using an iBlot 3 system (ThermoFisher), followed by 1-hour incubation in blocking buffer composed of 5% v/v skim milk in Tris-buffered saline with 0.1% v/v Tween-20 (TBST) at room temperature. After the blocking step, blots were incubated overnight or the weekend at 4°C with specific primary antibodies: anti-mcGAS (Cell Signaling, #31659T), anti-hcGAS (Cell Signaling, #15102), anti-p-IRF3 (abcam, #ab76493), anti-IRF3 (Cell Signaling, #11904), anti-p-STING (Cell Signaling, #50907), anti-STING (Cell Signaling, #13647), and anti-GAPDH (Cell Signaling, #2118). The blots were then washed for 5 min in TBST solution and repeated three times then incubated with secondary antibody anti-rabbit IgG horseradish peroxidase (HRP)-linked (Genesee Scientific, #20-303). Membranes were then incubated with SuperSignal™ West Pico PLUS Chemiluminescent Substrate (ThermoFisher Scientific, 32106) and imaged using a ChemiDoc XRS+ System (Bio-Rad).

## Acknowledgements

We thank Billy Passauer for IT support and structural biology applications used in this project were compiled and configured by SBGrid ^65^. We thank Duc Le, Evan Cramer, and Blerta Xhemalçe for discussion. We thank Alice Telesnitsky for advice on generating viruses and stable cell lines for early pilot experiments. We thank Jinwei Zhang and Eric Sundberg for suggestions on the manuscript. We thank Paul Bieniasz for sharing reagents and suggestions on viral production and stable cell line generation. We thank the Ortlund lab and the Sundberg lab in the Department of Biochemistry at Emory University for access to their Sartorius Octet BLI instrument and plate reader, respectively. This work was supported by an R00 AI169473 and U54 AI170660 to C.B.N. and a GPTP grant number GM149422 to A.H. Some of this study was supported in part by the Emory Glycomics and Molecular Interactions Cores (EGMIC)(RRID:SCR_023524), which is subsidized by the Emory University School of Medicine and is one of the Emory Integrated Core Facilities. Some of the work was also supported by the Imaging, Omics and Neuroscience departmental core (ION core). Additional support was provided by the National Center for Advancing Translational Sciences of the National Institutes of Health under Award Number UL1TR002378. The content is solely the responsibility of the authors and does not necessarily reflect the official views of the National Institutes of Health. Access to NYX beamline 19-D at the National Synchrotron Light Source II (NSLS-II) was provided through the Southeast Regional Collaborative Access Team (SER-CAT). SER-CAT is supported by its member institutions, equipment grants (S10_RR25528, S10_RR028976 and S10_OD027000) from the National Institutes of Health, and funding from the Georgia Research Alliance. Some of the research used resources of the National Synchrotron Light Source II, a U.S. Department of Energy (DOE) Office of Science User Facility operated for the DOE Office of Science by Brookhaven National Laboratory under Contract No. DE-SC0012704. NYX detector instrumentation was supported by grant S10OD030394 through the Office of the Director, National Institutes of Health. Molecular graphics and analyses were performed with UCSF ChimeraX, developed by the Resource for Biocomputing, Visualization, and Informatics at the University of California, San Francisco, with support from National Institutes of Health R01-GM129325 and the Office of Cyber Infrastructure and Computational Biology, National Institute of Allergy and Infectious Diseases.

## Author Contributions

C.B.N. designed and conceptualized the project. X.L., J-A. J., H. M. H. and C.B.N. prepared proteins. X.L., J-A. J., A.H. and T.S.W. performed mutagenesis. X.L. and A.H. performed enzymatic reactions. A.F. performed BLI measurements. Y.L., A.H., G.D., S.Z. and B.R. collected and analyzed the MS data. S. K. generated retroviral particles and established a stable cell line used in pilot experiments. J-A. J. prepared crystals. C.B.N. designed all crystallography constructs, picked crystals, collected and processed Xray data, built and refined the model, and performed the structural analysis. X.L. generated all retroviral particles and stable cell lines used in the manuscript, and performed all the cell work and westerns. C.B.N. wrote the manuscript with input from the remaining authors.

## Data availability

Atomic coordinates and structure factor amplitudes for the mcGAS complex with DNA-RNA hybrid have been deposited at the Protein Data Bank under accession codes 12CB. pRetro-TRE3G plasmids used to generate cell lines with stable doxycycline-inducible expression of cGAS variants will be deposited to Addgene.

## List of Supplementary Materials

Extended Data Tables 1 to 5.

Extended Data Figures 1 to 10.

